# GPSNet: Locality-Aware Gene Queries for Scalable Subcellular Gene Spatial Pattern Classification

**DOI:** 10.64898/2026.11.29.769714

**Authors:** Jinghao Wang, Xilin Dang, Chang-Yu Hsieh, Chunbin Gu, Pheng-Ann Heng

## Abstract

Imaging-based spatial transcriptomics measures millions of subcellular RNA coordinates. Predicting gene-level localization requires aggregating dense point sets. We introduce *GPSNet*, an encoder–decoder transformer that combines KNN-restricted attention for dense molecular point sets with learnable gene queries for gene-level prediction. We evaluate it using *GPSBench*, a standardized suite spanning three public seqFISH+, MERFISH, and CosMx datasets, fixed field-of-view splits, common classification metrics, and runtime measurement. GPSNet reaches mean macro-F1 of 71.03, 72.87, and 68.28% against computational references across three seeds. It outperforms spatial shuffling on all three tasks and performs similarly to PTv3 on U-2 OS and Lung. We assess agreement with human labels, prediction on held-out Lung genes, and sparse-attention runtime. The study provides a reference model and standardized comparison protocol while identifying independently validated annotations as a priority for future evaluation. Data and code are available at https://huggingface.co/datasets/king159/GPSBench and https://github.com/king159/GPSNet, respectively.

## 1 Introduction

Spatial transcriptomics (ST) has transformed the study of cellular organization by measuring gene expression while preserving spatial context [22, 28, 30]. Recent high-resolution imaging-based technologies, including MERFISH [9], CosMx [23], and PHOTON [24], now resolve RNA molecules at subcellular scales as fine as 0.1 ~ 0.2 *µ*m. These advances make it possible to study not only which genes are expressed in a cell, but also how their transcripts are spatially organized within that cell. Such intracellular RNA localization is tightly linked to cellular function, enabling localized translation, coordinated regulation, polarity establishment, and spatially restricted responses to environmental cues [3, 8, 17].

A key computational problem is **subcellular gene spatial pattern classification**: assigning each detected gene in a cell one or more localization categories, such as *nuclear, cytoplasmic*, or *membrane/cell-edge*, from the coordinates and identities of its RNA molecules. This task differs from compartment segmentation: imaging stains delineate cellular regions, whereas pattern classification summarizes how a gene’s transcripts are distributed with respect to those regions. Automating this annotation can support large-scale studies of localization phenotypes that would be impractical to inspect cell by cell [21, 25, 27]. Figure 1 summarizes the scientific task, the molecule-to-gene design of GPSNet, and the bounded interpretation of GPSBench.

**Figure 1:**
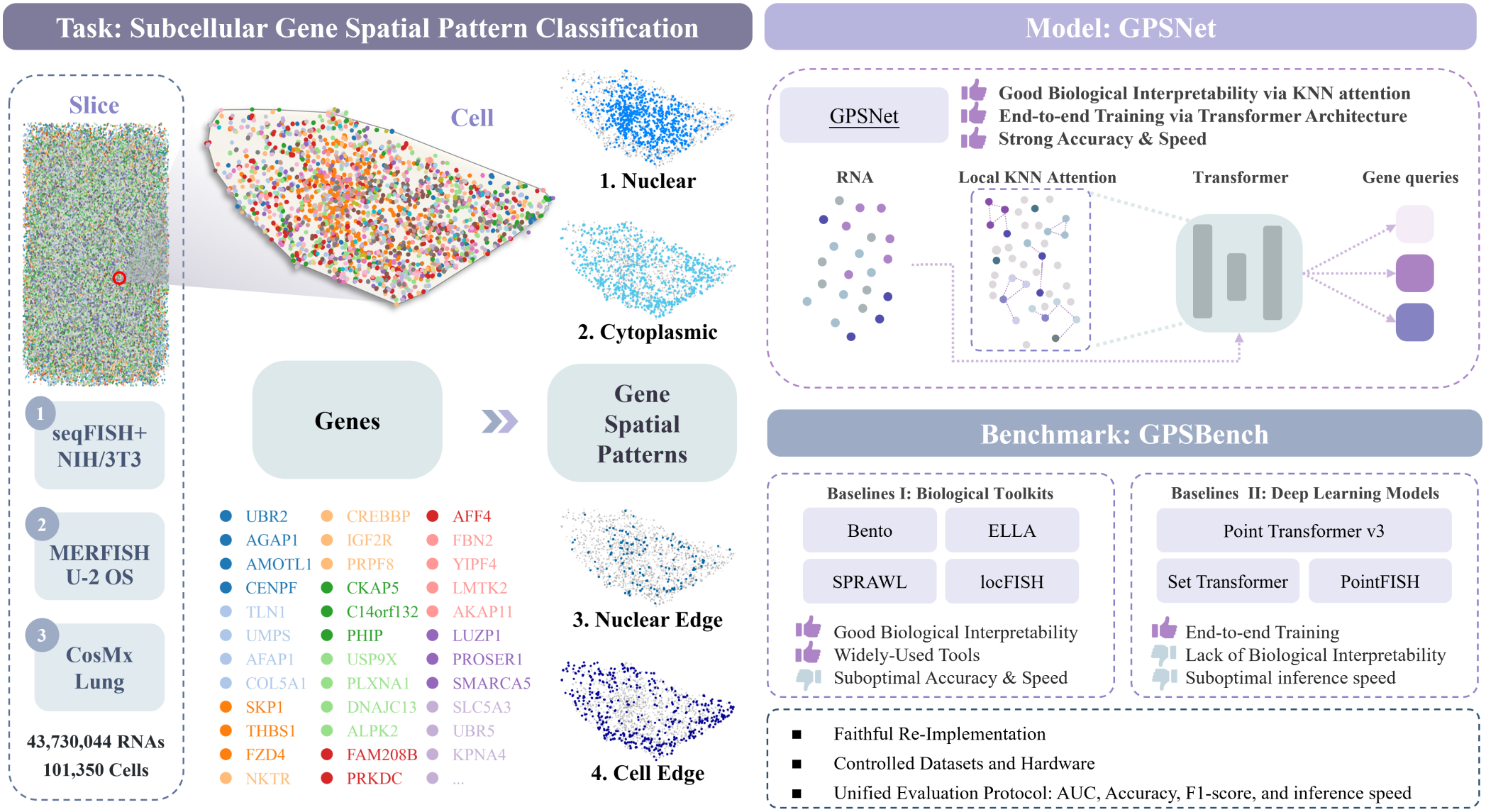
Overview of GPSNet and GPSBench. Subcellular RNA coordinates define a gene-level localization task. GPSNet uses KNN-restricted attention to encode local molecular neighborhoods and learnable gene queries to aggregate molecule representations into gene-level pattern predictions. GPSBench spans three platform-specific datasets and includes biological toolkit and deep-learning baselines.

Two obstacles make this problem difficult to study computationally. First, a cell may contain hundreds to tens of thousands of detected molecules, making global self-attention expensive. Second, molecule-level inputs must be aggregated into gene-level outputs without discarding their spatial arrangement. Evaluation is also fragmented: existing tools use different inputs, preprocessing steps, label ontologies, and metrics [20, 29]. Moreover, available annotations are not a universal biological gold standard. In the datasets used here, reference annotations are produced either by an existing computational toolkit or by a platform segmentation pipeline. A useful comparison must therefore standardize the protocol while preserving this distinction between *annotation agreement* and *biological accuracy*.

We address the modeling obstacles with **GPSNet**, an encoder–decoder transformer designed for dense molecular point sets. Its encoder restricts attention to spatial K-nearest-neighbor neighborhoods, reducing the number of allowed attention edges from *O* (*L*^2^) to *O* (*LK*). The sparse implementation processes those edges directly. Its decoder uses learnable gene queries to aggregate representations of each gene’s molecules into gene-level predictions. Those representations incorporate spatial context from neighboring molecules across genes.

To evaluate this model under consistent conditions, we introduce **GPSBench**, an initial multi-platform evaluation suite built from three public seqFISH+, MERFISH, and CosMx datasets. The suite fixes preprocessing, field-of-view splits, classification metrics, and runtime measurement. Each dataset remains a separate platform-specific task with its own gene vocabulary and label ontology. GPSNet exceeds nonspatial and spatial-shuffle controls on all three tasks. Comparisons with PTv3 are close on U-2 OS and Lung.

Our contributions are summarized as follows:

a. **Task-aligned model**. We introduce GPSNet, which combines KNN-restricted attention for dense molecular point sets with learnable gene queries for molecule-to-gene aggregation.
b. **Standardized evaluation infrastructure**. We introduce GPSBench, an initial evaluation suite spanning three public datasets, fixed field-of-view splits, common metrics, and explicit annotation provenance.
c. **Bounded empirical findings**. Controlled comparisons measure the contribution of spatial arrangement. Evaluations on human annotations and held-out Lung genes probe the scope of the benchmark, and matched runtime measurements quantify the effect of sparse attention.

## 2 Related Work

### Subcellular spatial transcriptomics and gene spatial pattern classification

Recent spatial transcriptomics technologies, particularly imaging-based platforms such as MERFISH and seqFISH+, enable subcellular-resolution localization of individual RNA molecules, creating new challenges beyond cell-level spatial analysis [32]. In contrast to tasks such as spatially variable gene detection or tissue domain identification, our setting focuses on the spatial organization of transcripts within individual cells. Gene spatial pattern classification asks whether a gene exhibits localization phenotypes such as nuclear enrichment, peripheral concentration, diffuse cytoplasmic spread, or punctate clustering. Existing approaches include feature-based tools, such as Bento [20] and locFISH [26], and statistical or model-based tools, such as SPRAWL [4] and ELLA [29]. Their outputs are not automatically interchangeable: input requirements, pattern ontologies, and statistical interpretations differ. GPSBench documents these distinctions for the toolkit and neural comparisons.

### Transformers for spatial biological data

Transformers have been successful in protein modeling, single-cell representation learning, and genome modeling [1, 16, 33], but their direct application to subcellular spatial transcriptomics is nontrivial. The input is naturally a set or point cloud of RNA molecules, often with tens of thousands of points per cell, making full self-attention computationally expensive. Recent work has explored graph-based and sparse-attention variants for structured biological data [2, 19]. GPSNet uses KNN-restricted attention as a spatial-locality inductive bias and gene-query decoding to align molecule-level inputs with gene-level outputs. PointFISH [15] applies attention to RNA point clouds and uses simulated localization patterns.

## 3 Task and Evaluation Suite: GPSBench

### 3.1 Problem Settings

We study **gene spatial pattern classification** within a single cell: given the detected RNA molecules of a cell and their spatial coordinates, the goal is to classify the spatial pattern(s) of each gene in that cell. Let *V* denote the gene vocabulary of size *G* = |*V*| and *C* the set of *C* = |*C*| spatial pattern classes. A cell *i* contains a variable number *L*_*i*_ of RNA molecules, represented as a set 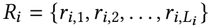, where each molecule *r*_*i*,ℓ_ is a tuple (*g*_*i*,ℓ_, p_*i*,ℓ_) with:

- *g*_*i*,ℓ_ ∈ *V*: the gene identity/class of the molecule;
- p_*i*,ℓ_ = (*x*_*i*,ℓ_, *y*_*i*,ℓ_) ∈ ℝ^2^: the 2D coordinates of the molecule in a cell-centric frame.

Some methods additionally take **optional auxiliary inputs** such as cell and/or nucleus outlines (segmentation masks/contours) to derive handcrafted spatial features.

Define the gene-presence mask for cell *i* as m_*i*_ ∈ {0, 1}^*G*^, where *m*_*i*_ [*j*] = 1 if and only if gene *v* _*j*_ is detected in *R*_*i*_ (i.e., ∃ ℓ : *g*_*i*,ℓ_ = *v* _*j*_). The learning target for cell *i* is the gene–pattern binary mask Y_*i*_ ∈ {0, 1}^*G*×*C*^ where:

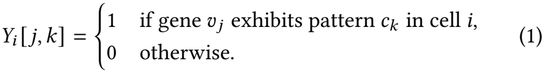

Multiple patterns may be true for the same gene, making it a multilabel classification task. Given *R*_*i*_, the model outputs scores Ŷ_*i*_ ∈ [0, 1]^*G*×*C*^ for all gene–pattern pairs in cell *i*.

### 3.2 Metrics

We use common classification metrics to quantify agreement with the supplied reference annotations. Macro-averaging gives each pattern class equal weight despite class imbalance, but these metrics do not independently establish biological validity.

#### Notation

Let there be *N* evaluated instances (present cell–gene pairs across cells), *C* pattern classes, and *G* genes. For each instance *n* and class *c*, the reference label is *y*_*nc*_ ∈ {0, 1} and the model’s predicted score is *s*_*nc*_ ∈ [0, 1]. For each class *c*, let *TP*_*c*_, *FP*_*c*_, *TN*_*c*_, *FN*_*c*_ be the true/false positive/negative counts aggregated over all *N* instances.

#### Area Under the ROC Curve (AUC)

We compute the receiver operating characteristic curve for each class *c* by varying the decision threshold over scores *s*_*nc*_. Its area is the probability that a randomly chosen positive scores above a randomly chosen negative, counting ties as half. The AUC is undefined if a class contains only positives or only negatives.

#### F1-score and Accuracy

For each class, we fit a threshold on *validation predictions only*, maximizing validation F1 and choosing the largest threshold in a tie. The selected checkpoint minimizes validation binary cross-entropy (BCE). We save these thresholds before evaluating test inputs, then use *ŷ*_*nc*_ = 1[*s*_*nc*_ ≥ *τ*_*c*_] for both test F1 and binary accuracy. We do not optimize thresholds on test or human labels. AUROC averages over classes for which it is defined.

The final reported metrics are F1_macro_, ACC_macro_, and AUC_macro_, which are the means of the respective per-class scores. We prioritize **F1-score** as the primary metric.

### 3.3 Dataset Construction and Overview

We curated three public high-resolution spatial transcriptomics datasets into an initial evaluation suite for gene spatial pattern classification. The datasets differ in assay, species, scale, gene panel, and annotation source. They are treated as three separate supervised tasks: a model is trained and evaluated within each dataset using its own gene vocabulary and label ontology. Numerical statistics are summarized in Table 1 and label distributions in Figure 2.

**Table 1:** Summary of the three evaluation datasets. Avg. RNAs/cell is the average number of detected RNA molecules per cell.

| **Dataset** | **# RNA** | **# Cell** | **# Gene** | **Avg. RNAs/Cell** | **# Pattern** | **Technology** | **Species** |
|---|---|---|---|---|---|---|---|
| NIH/3T3 [12] | 2,724,808 | 179 | 3,721 | 15,222 | 4 | seqFISH+ | Mouse |
| U-2 OS [20] | 10,634,467 | 1,022 | 130 | 10,405 | 4 | MERFISH | Human |
| Lung [13] | 30,370,769 | 100,149 | 960 | 303 | 3 | CosMx SMI | Human |
| **Total** | **43,730,044** | **101,350** | - | **431** | - | - | - |

**Figure 2:**
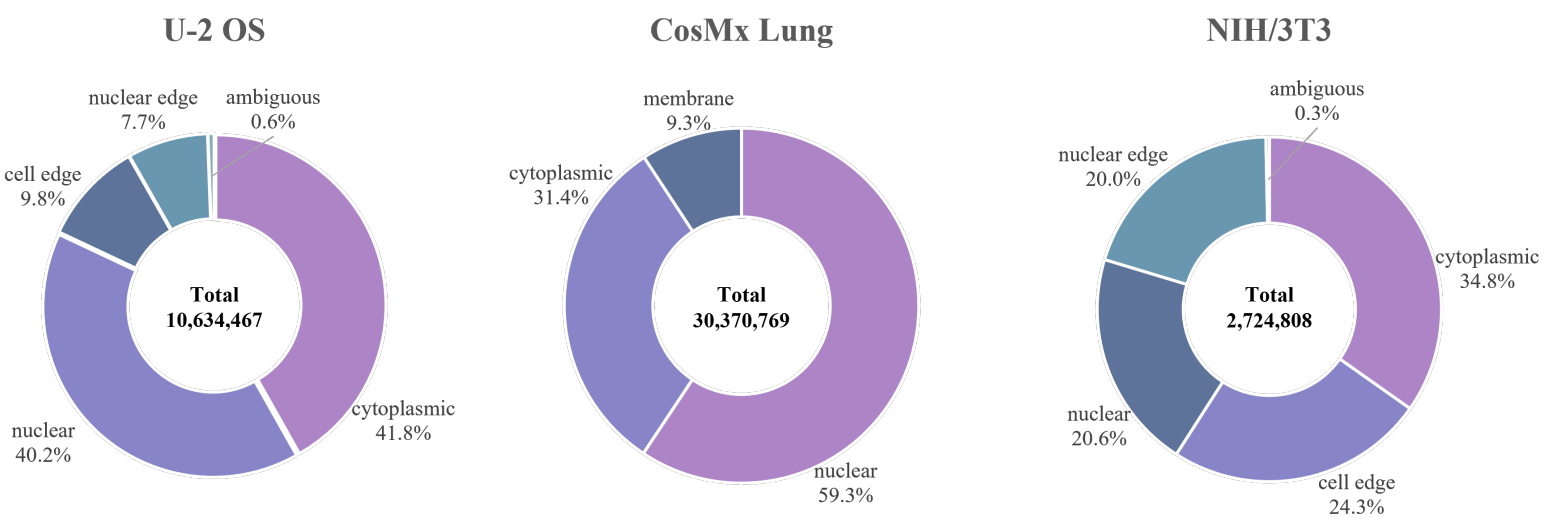
Molecule-level distribution of supplied reference annotations in each dataset. Totals count detected RNA molecules; *ambiguous* molecules in U-2 OS and NIH/3T3 belong to cell–gene pairs carrying two Bento-derived spatial-pattern labels.

### NIH/3T3 fibroblast cells [12]

The original seqFISH+ study assayed 10,000 genes; the processed benchmark retains 3,721 genes in 179 murine fibroblast cells using seqFISH+ technology, with a total of 2.7M molecules. Its four reference patterns—*cell edge, cytoplasmic, nuclear*, and *nuclear edge*—were generated by Bento [20]. The high number of RNAs per cell (~ 15k) tests inference on long molecular point sets.

#### U-2 OS cells [20]

This Bento release contains about 10M RNAs across 1,022 human osteosarcoma cells and 130 genes; Chen et al. [9] describe the MERFISH technology. Its four reference patterns—*cell edge, cytoplasmic, nuclear*, and *nuclear edge*—were also generated by Bento [20].

#### Lung tissue [13]

The 960-plex NSCLC public release of CosMx SMI contains over 30M molecules across 100k cells from human non-small-cell lung cancer tissue and profiles a targeted panel of 960 genes [5]. The released transcript table assigns each molecule a CellComp category through the CosMx segmentation pipeline. For a present cell–gene pair, the reference target records the category or categories attached to that gene’s molecules: *nuclear, membrane*, or *cytoplasmic*.

#### Dataset splitting and filtering

We use the source field-of-view (FOV) splits at approximately 80:10:10. The train/validation/test FOV counts are 13/2/2 for NIH/3T3, 56/7/7 for U-2 OS, and 24/3/3 for Lung. This design measures generalization across imaging regions within each cohort. Preprocessing details appear in Appendix A.

The table reports source/curated dataset statistics. Removing 66,314 Lung negative-control probes reduces the processed inputs to 43,663,730 RNAs in 101,347 nonempty cells. NIH/3T3 and U-2 OS retain RNAs and scored pairs only where references are finite and at least one pattern is positive. This removes 1,806,362 and 4,652,675 assigned known-gene RNAs, respectively, beyond the vocabulary restriction. The computational-reference evaluation therefore conditions both the input cloud and scored pairs on the annotations. The human-consensus evaluation separately assesses unfiltered inputs. Lung has no positive-pattern filter. All methods depend on upstream segmentation for cell assignment.

The NIH/3T3 and U-2 OS annotations create a methodological dependency: models are trained and evaluated against labels generated by Bento. Bento is therefore omitted from their quantitative comparisons.

### 3.4 Baselines

#### Biological toolkits

GPSBench includes four biological toolkits with different inputs and inference procedures, including handcrafted spatial features, random-forest classification, clustering, and statistical scores. The toolkit adaptations and label mappings appear in Appendix B.

a. **Bento** [20], extracts 13 spatial features from ST data with both cell and nuclear outlines, and leverages random forests for pattern classification;
b. **ELLA** [29], models gene expression as a 1D NHPP with Adam-optimized intensity functions and performs clustering to derive results;
c. **SPRAWL** [4], a non-parametric statistical method that computes rank and 4 permutation-based scores for gene spatial patterns;
d. **locFISH** [26], which extracts 23 hand-crafted spatial features and employs random forest classification to identify RNA localization patterns.

#### Neural comparators and controls

We evaluate Set Transformer [18], Point Transformer v3 (PTv3) [31], and PointFISH [15] on all three datasets and on both human-annotated datasets (Section 5.4). Model settings and selection appear in Appendix D.

Gene-only and gene-plus-abundance controls quantify nonspatial information. Spatial shuffling randomly reassigns gene IDs among RNA positions within each cell, preserving gene counts and the coordinate cloud. We train the shuffle baseline on these inputs. Matched full attention changes only encoder restriction. On U-2 OS, a boundary variant adds signed cell/nuclear distances and an inside-nucleus indicator. These controls isolate specified factors without claiming an exhaustive, equally tuned model search.

## 4 GPSNet: Locality-Aware Gene-Query Transformer

We propose GPSNet to address two properties of this task: dense, unordered molecule-level inputs and gene-level outputs.

### Design motivation

The architecture maps a variable-length, unordered molecule set to fixed, gene-indexed predictions. Three task properties determine how it exchanges and aggregates information:

a. **Spatial locality is a useful inductive bias**. Localization categories are defined by spatial arrangements such as local enrichment, dispersion, and concentration near cellular compartments. Global self-attention used in standard transformers exposes each molecule to all others, including distant pairs that may be less relevant to these arrangements. We instead restrict candidate interactions to KNN spatial neighborhoods and model the cell through repeated local exchanges. Stacked encoder layers still propagate information beyond a single neighborhood.
b. **Dense cells require sparse attention**. A cell can contain hundreds to tens of thousands of molecules (Table 1), with substantial variation across cells and assays. A global attention matrix incurs quadratic computation and memory in the molecular sequence length *L*. Restricting each molecule to *K* neighbors reduces the allowed edge count from *O* (*L*^2^) to *O* (*LK*) for *K* ≪ *L*. The original dense-mask implementation did not realize sparse scaling. Our subsequent sparse kernel directly visits these edges; KNN construction and decoder costs are measured separately.
c. **Molecule inputs require gene-level aggregation**. The inputs are molecules with repeated gene identities, whereas the outputs are one multi-label vector per gene. Per-gene averaging can discard heterogeneous spatial structure, while processing genes independently forgoes shared cellular context. Inspired by set-based detection models [7, 10], learnable gene queries provide a fixed, gene-indexed output interface. Decoder cross-attention lets each query retrieve its own gene’s molecules from the jointly encoded set, converting variable-length molecule representations into aligned gene–pattern predictions.

#### Architecture

GPSNet contains (1) a coordinate-encoding MLP, (2) a gene-embedding layer, (3) a transformer encoder with KNN-restricted spatial-locality attention, (4) a transformer decoder with interleaved self-attention and cross-attention, and (5) a multi-label classification head. RMSNorm [34] and GELU [14] activations are used throughout. We add no sequence positional encoding because the molecules form an unordered set; their coordinates enter through the coordinate encoder and define the KNN neighborhoods. The architecture is illustrated in Figure 3.

**Figure 3:**
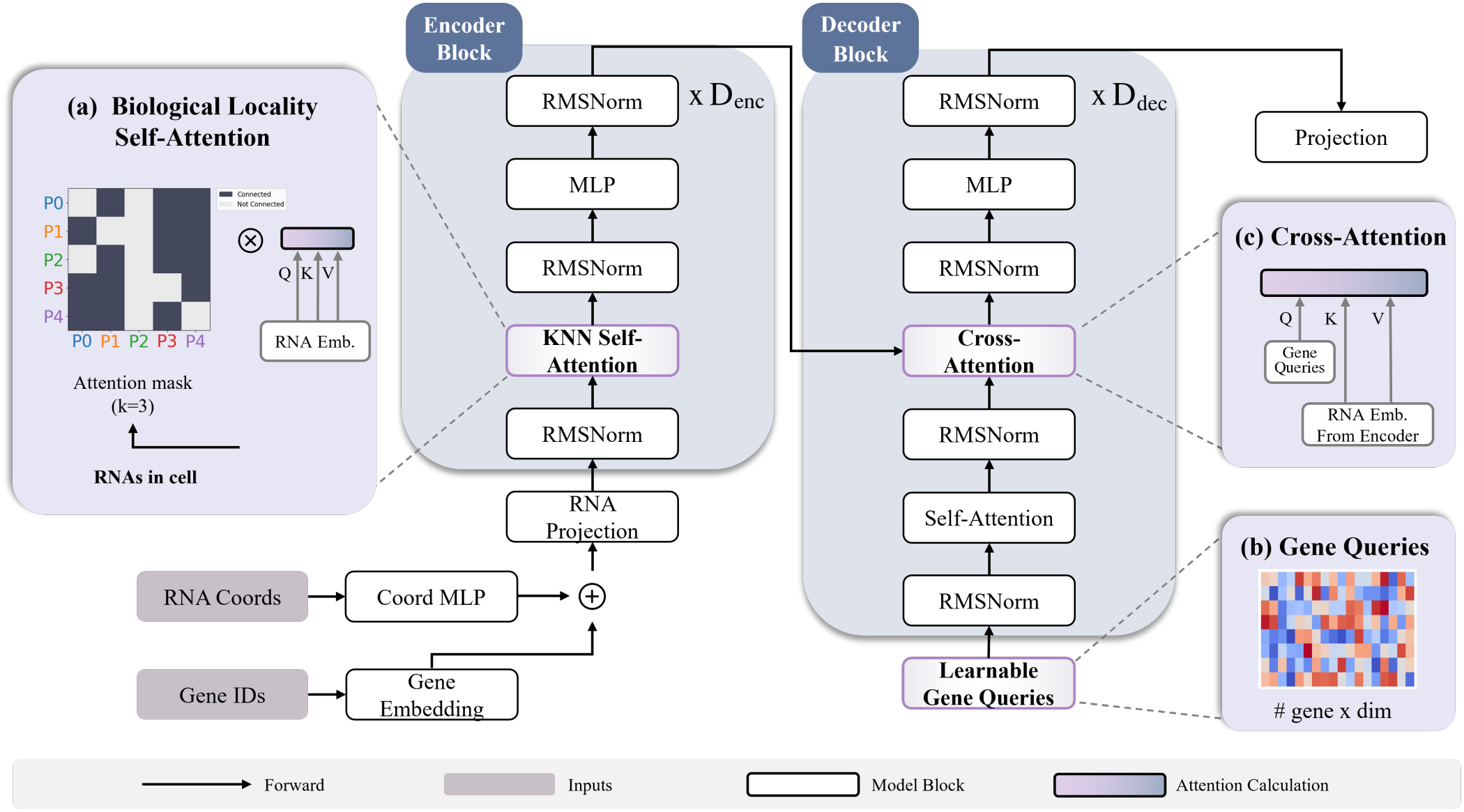
The architecture of GPSNet. The model takes RNA molecules, defined by their gene type and spatial coordinates, as input. These are converted into embeddings and processed by a transformer encoder-decoder structure. The final output is a multi-label prediction of gene spatial patterns. The key components of our architecture are: (a) Spatial-Locality Self-Attention in the encoder to model relationships between neighboring molecules efficiently, (b) Learnable Gene Queries in the decoder that act as prototypes for different genes, and (c) Cross-Attention, which allows the decoder to aggregate gene embeddings from the encoder’s RNA representation of the cell. Residual connections in the transformer blocks are omitted for clarity.

#### Forward

For a cell with *L* molecules and hidden width *d*, the forward pass consists of four stages:

1. **Embedding**: The coordinates and gene classes of each RNA molecule are projected into R^*d*^ using the coordinate MLP and gene embedding layer, respectively, and summed into 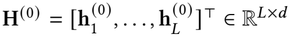.
2. **Encoder**: *D*_enc_ locality-aware encoder blocks update the molecular representations as H^(*l*)^ = EncoderLayer(H^(*l* −1)^) for *l* = 1, …, *D*_enc_.
3. **Decoder**: *D*_dec_ decoder blocks take learnable gene queries Q = [q_1_, …, q_*G*_]^⊤^ ∈ ℝ^*G*×*d*^ and attend to 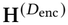 to produce 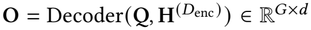) ∈ ℝ^*G*×*d*^. Cross-attention allows query *g* to access valid RNAs with identity *g* only; absent genes have no valid cross-attention keys and do not enter the loss or metrics. Self-attention within the decoder allows present gene queries to interact, interleaved with cross-attention in each block.
4. **Classification**: A two-layer GELU MLP head followed by sigmoid maps O row-wise to multi-label scores Ŷ = *σ* (MLP(O)) ∈ [0, 1]^*G*×*C*^.

#### Implementation complexity

At fixed width and head count, sparse encoder attention visits *LK* edges. Grouped cross-attention visits at most *L* valid gene–RNA pairs rather than evaluating the dense *G* × *L* grid; it preserves the original mask semantics and checkpoint shapes. Gene-query self-attention remains *O* (*G*^2^). Projection, feed-forward, grouping, and neighbor-search costs remain.

Automatic dispatch uses grouping for supported CUDA inputs with padded *GL* ≥ 8,000,000 and zero attention dropout; smaller shapes and unsupported cases use the reference SDPA path. This timing-derived heuristic is not a universal crossover. We evaluate whole-model time and memory in Section 5.5.

## 5 Experiments

### 5.1 Main Results

#### Training and evaluation

The three-seed evaluations use disjoint FOVs for training, validation, and testing. Checkpoints minimize validation BCE. Each class threshold maximizes validation F1, with the largest threshold breaking ties, and is frozen before test evaluation. Only present cell–gene pairs contribute to loss and metrics. Comparator settings and evaluation protocols are described in Appendix D.

#### General and task-specific comparators

Set Transformer reaches 50.38 ± 3.43% on NIH/3T3. PTv3 reaches 73.39 ± 0.59% on U-2 OS and 67.25 ± 0.30% on Lung. GPSNet minus PTv3 is −0.52 pp [−2.62, +1.43] and +1.03 pp [−0.35, +2.23], respectively; neither interval establishes superiority. PointFISH reaches 41.55, 43.58, and 60.76%. Toolkit inputs and label mappings follow their method-specific procedures (Appendix B; qualitative examples in Figure 4). Ranks across protocols describe the reported point estimates.

**Figure 4:**
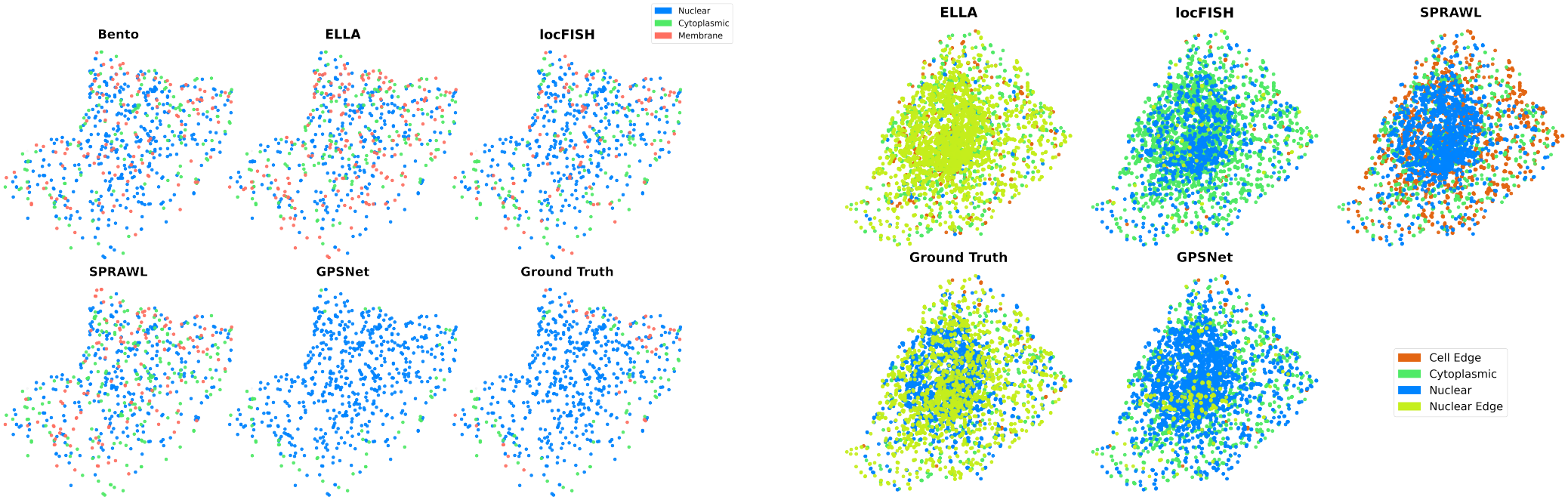
Qualitative prediction examples on Lung (left) and U-2 OS (right) from the toolkit comparison. Each detected RNA molecule is colored by a predicted or computational-reference (*Ground Truth*) localization category for its cell–gene pair.

### 5.2 Ablation Study

#### Spatial arrangement contributes beyond identity and abundance

Table 3 reports the controls in NIH/3T3, U-2 OS, and Lung order. Relative to a training-derived gene prior, GPSNet gains 17.96, 18.90, and 11.32 percentage points (pp); relative to gene plus abundance, they are 17.06, 17.73, and 8.32 pp. Spatial shuffling preserves each gene’s abundance and the complete cellular coordinate cloud, but permutes gene IDs among positions. GPSNet exceeds this control by 16.47, 18.13, and 6.91 pp, with descriptive paired seed/FOV/cell 95% intervals [12.60, 19.59], [16.10, 20.16], and [3.41, 9.08]. These differences support predictive spatial information under the supplied reference ontology.

**Table 2:** Agreement with computational reference annotations (%). F1-Score, AUC, and ACC denote macro-F1, AUROC, and binary accuracy. Values with uncertainties are mean ± sample SD over three seeds. ELLA on Lung uses a sample of 2,000 cells. Bento supplies the NIH/3T3 and U-2 OS labels and is omitted there. Bold and underline mark the two highest reported point estimates.

| **Dataset** | **Method** | **F1-Score ↑** | **AUC ↑** | **ACC ↑** |
|---|---|---|---|---|
| NIH/3T3 | ELLA | 11.11 | 50.16 | 77.35 |
|  | SPRAWL | 23.58 | 67.33 | 80.43 |
|  | locFISH | 32.90 | 62.53 | 65.55 |
|  | Set Transformer | 50.38 ± 3.43 | 73.37 ± 0.84 | 66.64 ± 1.58 |
|  | PTv3 | 69.12 ± 0.32 | 88.19 ± 0.31 | 82.36 ± 0.56 |
|  | PointFISH (2D RNA-only) | 41.55 ± 0.23 | 62.14 ± 0.29 | 51.96 ± 2.46 |
|  | GPSNet (Ours) | **71.03** ± 1.36 | **90.49** ± 0.82 | **84.19** ± 0.79 |
| U-2 OS | ELLA | 6.29 | 50.17 | 78.36 |
|  | SPRAWL | 21.09 | 68.94 | 78.98 |
|  | locFISH | 34.15 | 60.17 | 63.25 |
|  | Set Transformer | 53.90 ± 0.43 | 79.17 ± 0.21 | 71.69 ± 0.77 |
|  | PTv3 | **73.39** ± 0.59 | 92.25 ± 0.21 | **87.76** ± 0.24 |
|  | PointFISH (2D RNA-only) | 43.58 ± 0.30 | 64.81 ± 0.95 | 55.53 ± 1.02 |
|  | GPSNet (Ours) | 72.87 ± 0.71 | **92.43** ± 0.33 | 87.26 ± 0.75 |
| Lung | Bento | 51.72 | 65.92 | 68.18 |
|  | ELLA | 25.27 | 65.57 | 53.36 |
|  | SPRAWL | 42.86 | 54.01 | 60.27 |
|  | locFISH | 49.69 | 73.42 | 69.76 |
|  | Set Transformer | 61.14 ± 0.12 | 72.41 ± 0.15 | 69.73 ± 1.07 |
|  | PTv3 | 67.25 ± 0.30 | 82.13 ± 0.37 | 77.27 ± 0.18 |
|  | PointFISH (2D RNA-only) | 60.76 ± 0.01 | 70.28 ± 0.02 | 70.55 ± 0.15 |
|  | GPSNet (Ours) | **68.28** ± 1.26 | **83.37** ± 1.34 | **77.95** ± 0.96 |

**Table 3:** Ablation and control results (%). Values are mean ± sample SD over three seeds. Gene-only priors are deterministic. The boundary variant uses cell and nuclear geometry on U-2 OS.

|  | **NIH/3T3** |  |  | **U-2 OS** |  |  | **Lung** |  |  |
| **Method** | F1 | AUC | ACC | F1 | AUC | ACC | F1 | AUC | ACC |
|---|---|---|---|---|---|---|---|---|---|
| Gene-only prior | 53.06 | 73.87 | 67.12 | 53.97 | 79.36 | 70.77 | 56.96 | 61.74 | 63.46 |
| Gene + abundance | 53.97 ± 0.15 | 76.07 ± 0.19 | 68.84 ± 0.69 | 55.14 ± 0.22 | 80.65 ± 0.12 | 73.96 ± 0.78 | 59.96 ± 0.06 | 67.88 ± 0.11 | 68.16 ± 0.30 |
| Spatial shuffle | 54.56 ± 1.45 | 77.80 ± 1.83 | 69.88 ± 4.21 | 54.74 ± 0.14 | 79.83 ± 0.21 | 75.40 ± 1.51 | 61.37 ± 0.16 | 72.07 ± 0.17 | 70.11 ± 0.11 |
| Matched full attention | 67.17 ± 0.09 | 88.41 ± 0.39 | 82.09 ± 0.79 | 66.75 ± 0.48 | 88.59 ± 0.37 | 82.59 ± 0.19 | 68.87 ± 0.21 | 84.11 ± 0.23 | 78.57 ± 0.37 |
| **GPSNet** | 71.03 ± 1.36 | 90.49 ± 0.82 | 84.19 ± 0.79 | 72.87 ± 0.71 | 92.43 ± 0.33 | 87.26 ± 0.75 | 68.28 ± 1.26 | 83.37 ± 1.34 | 77.95 ± 0.96 |
| GPSNet + boundaries | — | — | — | 78.11 ± 0.39 | 95.09 ± 0.19 | 89.94 ± 0.31 | — | — | — |

The matched full-attention variant changes the encoder restriction while retaining the decoder and training protocol. GPSNet minus full attention is +3.86 pp [0.69, 8.84] on NIH/3T3, +6.11 pp [4.53, 7.69] on U-2 OS, and −0.59 pp [−1.74, 0.22] on Lung. Thus locality helps the two dense-cell tasks but is not uniformly better. In Lung, 46.2% of test cells contain at most 257 retained RNAs, so *K* = 256 connects every other RNA in those cells; full attention additionally permits self edges.

Adding signed cell/nuclear boundary distances and an inside-nucleus indicator raises U-2 OS macro-F1 to 78.11 ± 0.39%, a 5.24 pp gain over GPSNet. This exposes the value of compartment geometry. Even the RNA-only model depends on upstream segmentation to assign molecules to cells.

A separate fixed-model gene-ID permutation preserves each true gene’s cloud and target routing, while renaming the learned RNA identities and queries together. Macro-F1 falls to 32.86 ± 8.17, 39.05 ± 1.35, and 52.21 ± 10.38%. Together with spatial shuffling, this indicates contributions from both identity and spatial arrangement, not identity invariance. Attention perturbations and query analyses are predictive sensitivity diagnostics, not biological mechanisms (Appendix F).

#### Query and attention diagnostics

After accounting for gene abundance and detection prevalence, query-update similarity is correlated with training label-profile similarity (0.190±0.012, 0.337± 0.043, and 0.170 ± 0.024 for NIH/3T3, U-2 OS, and Lung). On U-2 OS, permuting queries with RNA identities and masks fixed increased BCE by 0.0992 [0.0307, 0.1748]. Swapping RNA identities at highly attended positions increased BCE by 0.0929 [0.0655, 0.1189] more than random swaps, and by 0.0136 [−0.0155, 0.0371] more than radial-matched swaps. The radial-matched intervals include zero across all three datasets, so the experiment leaves the contribution beyond radial position unresolved.

### 5.3 Strict Gene Holdout

We fix a label-independent partition of Lung into 768 seen and 192 held-out genes. All held-out RNAs and labels are removed before normalization and KNN construction for training and validation. Their embedding and query rows remain frozen at initialization. Model selection and thresholds use seen-gene validation only. At test time the model sees the full RNA cloud and the primary metrics score 291,410 held-out cell–gene pairs in 10,825 cells from three FOVs. GPSNet achieves 66.42 ± 0.20% held-out macro-F1 (Table 4). Its gains over shuffle, PointFISH, and the global class prior are 8.67 pp [4.84, 11.17], 7.58 pp [0.57, 11.58], and 11.95 pp [4.10, 16.16]. Intervals condition on this partition and three source FOVs. This post-benchmark diagnostic demonstrates same-platform cold-start performance; it does not establish independent-panel, cross-platform, or biological generalization.

**Table 4:** Strict Lung gene holdout (%). Mean ± sample SD across three seeds; the global prior is deterministic. One fixed gene partition and the existing platform are used.

| Method | Macro-F1 | AUROC | Binary accuracy |
|---|---|---|---|
| GPSNet | 66.42 ± 0.20 | 82.55 ± 0.27 | 78.17 ± 0.06 |
| Spatial shuffle | 57.75 ± 0.48 | 68.66 ± 0.17 | 70.11 ± 0.67 |
| PointFISH (2D RNA-only) | 58.84 ± 0.17 | 69.12 ± 0.30 | 70.29 ± 0.23 |
| Global class prior | 54.47 | 50.00 | 40.48 |

### 5.4 Matched Human-Consensus Evaluation

Public manual consensus annotations from Bento Table S4 [20] provide a distinct target source within the existing cohorts. All neural fits exclude human-annotated FOV 0 from training, checkpoint selection, and calibration. Set Transformer, PTv3, and PointFISH select settings on the remaining validation FOVs, using three candidates and three seeds per method and dataset (54 fits and 18 selected human evaluations). GPSNet uses six FOV-excluded fits. All methods receive identical unfiltered vocabulary-matched human-test clouds and score identical eligible pairs: 137 in 14 NIH/3T3 cells and 214 in 15 U-2 OS cells. Human labels never select thresholds.

Table 5 does not show consistent GPSNet superiority. PTv3 has the highest NIH/3T3 mean (46.91%); U-2 OS means for GPSNet (38.80%), PTv3 (39.05%), and stored references (39.31%) are close. Stored references are the released labels. Human “none” targets remain all-zero vectors across the four classes, rather than forming a fifth macro-F1 class. GPSNet predicts all zeros for none of the four NIH/3T3 none pairs and only 0.88–2.65% of 113 U-2 OS none pairs across seeds. Training/calibration retain benchmark curation, so human evaluation changes both targets and input distribution. Rare classes, one FOV per cohort, and inherited settings limit the conclusions.

**Table 5:** Human-consensus macro-F1 (%). Identical 137 NIH/3T3 and 214 U-2 OS pairs for every method. Neural values are three-seed means ± sample SD. Each dataset contributes one FOV.

| Method | NIH/3T3 | U-2 OS |
|---|---|---|
| GPSNet | 41.30 ± 5.40 | 38.80 ± 3.28 |
| Set Transformer | 37.83 ± 0.69 | 28.41 ± 1.70 |
| PTv3 | 46.91 ± 5.75 | 39.05 ± 2.49 |
| PointFISH adaptation | 28.95 ± 1.33 | 24.93 ± 0.81 |
| Gene prior | 37.08 | 30.26 |
| Stored references | 38.11 | 39.31 |

### 5.5 Measured Computational Scaling

The accuracy experiments use dense masks. The runtime experiments use the same checkpoints and attention edges to compare sparse KNN attention and grouped gene cross-attention. The encoder directly processes *LK* edges; the grouped decoder processes at most *L* gene–RNA pairs. Gene-query self-attention remains *O* (*G*^2^), and projections, feed-forward layers, grouping, and KNN construction remain part of the complete cost.

Across 54 scaling conditions, we vary the vocabulary (*G* = 130, 960, or 3,721), RNA count (256, 1,024, 4,096, 8,192, 16,384, or 32,768), and three encoder backends. In these measurements, sparse KNN is not always faster than optimized full attention. With the original decoder and *G* = 960, sparse/full forward times are 16.78/14.82 ms at *L* = 4096 and 109.29/173.58 ms at *L* = 32768. We also scan all 101,347 processed cells to choose the largest real input without subsampling (Table 6). With sparse encoding fixed, grouping reduces forward time from 139.72 to 91.22 ms (1.53×), training time from 701.51 to 467.55 ms (1.50×), and inference memory from 1.901 to 1.633 GB; training memory does not decrease. With grouping fixed, sparse versus full encoder attention gives a 1.61× forward gain but 1.96% higher inference memory. The combined 2.12× gain relative to full attention with the original decoder must not be attributed solely to KNN.

**Table 6:** Complete-model timing and peak allocated memory. NIH/3T3 cell 3-10 (29,721 RNAs, 3,721 genes). All rows use the same seed-42 checkpoint, BF16, batch one, *K* = 256, and cached neighbors.

| Encoder / decoder | Forward (ms) | Train (ms) | Infer. (GB) | Train (GB) |
|---|---|---|---|---|
| full / dense | 193.78 | 899.38 | 1.865 | 4.740 |
| sparse / dense | 139.72 | 701.51 | 1.901 | 4.805 |
| full / grouped | 146.91 | 667.10 | 1.601 | 4.753 |
| sparse / grouped | 91.22 | 467.55 | 1.633 | 4.814 |

With the grouped decoder and cached-input transfer, the sparse encoder takes 94.21 ms versus 147.09 ms for full attention. Rebuilding exact single-threaded CPU KNN costs 1,139.53 ms and raises sparse/grouped latency to 1,237.06 ms, eliminating that advantage. Timings exclude disk I/O, normalization, loading, and compilation. Numerical regression and typical-cell dispatch checks are detailed in Appendix G; they do not replace the three-seed scientific results.

## 6 Conclusion

We introduced **GPSNet**, a transformer combining KNN-restricted spatial-locality attention with gene-query aggregation for subcellular gene spatial pattern classification. **GPSBench** provides the supporting evaluation infrastructure: three platform-specific tasks, fixed field-of-view splits, common metrics, and runtime measurement. Under this protocol, GPSNet improves agreement with computational references over spatial shuffling and performs similarly to PTv3 on U-2 OS and Lung. Future progress depends on expert- or experimentally validated annotations and evaluation of downstream biological utility.

## 7 Limitations and Ethical Considerations

### Limitations

NIH/3T3 and U-2 OS use Bento-derived labels and reference-conditioned input filtering. Lung targets inherit CosMx segmentation errors, and every RNA cloud depends on upstream cell assignment. Human labels cover one FOV per cohort, with rare positives, a shift to unfiltered inputs, and weak recognition of the none pattern. Independent cohorts, orthogonal imaging, and perturbations remain untested. The main intervals use two, seven, and three test FOVs, and holdout uses one fixed gene partition. Historical settings and unequal validation searches limit model rankings. Sparse-kernel gains depend on input size, vocabulary, hardware, and cached KNN. Online preprocessing can dominate latency.

### Ethical considerations

This study analyzes publicly released

RNA coordinates and reference labels. It recruited no new participants and collected no specimens. The CosMx source study reports informed consent and ethics committee oversight for NSCLC tissue collection [13]. Coverage is limited to the sampled cell lines, tissue, and gene panels. Clinical interpretation would require independent biological and clinical validation.

## 8 Generative AI Usage

We use generative AI tools to improve the clarity and grammar of the text.

## Acknowledgments

The work described in this paper was supported by the Research Grants Council of the Hong Kong Special Administrative Region, China under Project T45-401/22-N.

## A Datasets Implementation

### A.1 Preprocessing

The NIH/3T3 [12], U-2 OS [20], and Lung [13] datasets are all publicly accessible. Cell and nuclear outlines for the NIH/3T3 and U-2 OS datasets were obtained from previously processed segmentations [20]. For the Lung dataset, because the original publication did not provide cell and nuclear outlines, we performed cell and nuclear segmentation following the official methods described in [13]. Specifically, we first extracted contours and then applied the Douglas–Peucker algorithm [11] to reduce the number of points (for noise control) from the corresponding TIFF images. The resulting outlines were assigned to cells within each field of view. We also filtered the probe genes in the datasets.

### A.2 Reference Annotation Construction

For NIH/3T3 and U-2 OS, we use the four pattern annotations produced by Bento [20]. A present cell–gene pair may carry more than one of these labels. Because these references are outputs of Bento rather than independent biological annotations, Bento is not included as a quantitative comparator on either dataset.

For Lung, the CellComp field assigns each detected molecule a nuclear, membrane, or cytoplasmic category through the CosMx segmentation pipeline [23]. For each present cell–gene pair, we collect the category or categories attached to its molecules as the reference target. These labels are independent of Bento but not of CosMx segmentation.

### A.3 Dataset Availability

The benchmark uses the Bento processed seqFISH+ Mouse 3T3 and MERFISH U-2 OS releases (https://doi.org/10.6084/m9.figshare.15109236.v2), and the Lung5 Rep1 subset of the public CosMx SMI 960-plex NSCLC dataset [5] (https://brukerspatialbiology.com/resources/smi-ffpe-dataset-lung5-rep1-data/). GPSBench uses the pinned st-data-distil snapshot. That snapshot preserves the original FOV splits and includes the reference annotations used to construct the benchmark. The GPSNet repository documents preprocessing, the split and label formats, and the benchmark commands. Release information for processed data is maintained in the repository.

## B Biological Toolkits Implementation

The toolkit scores in Table 2 (and qualitative examples in Figure 4) use the inputs and scoring protocols described below.

- **Bento** [20]. Bento was installed via bento-tools with careful dependency management. The implementation followed the Data Prep Guide to format transcript coordinates and cell segmentation for Bento’s spatial analysis pipeline. Their GitHub repository is provided if readers need more information: https://github.com/YeoLab/bento-tools.
- **ELLA** [29]. ELLA was implemented using Poetry for dependency management, following the official documentation. Data preparation involved converting AnnData objects to pickle files and then generating JSON files via command-line tools. ELLA outputs five clusters that were mapped to our categories: the red cluster (nuclear), the yellow cluster (nuclear edge), the green cluster (cytoplasmic), the blue cluster (cell membrane), and the fifth cluster (mixed patterns). On Lung, full evaluation was projected to exceed 100 days, so we randomly sampled 2,000 cells in the historical evaluation. This result is not directly equivalent to full-dataset evaluation. The repository is available at https://github.com/jadexq/ELLA.
- **SPRAWL** [4]. SPRAWL was installed via PyPI and required converting data into HDF5 format. SPRAWL computes three scores per gene-cell pair: peripheral (tendency toward the cell membrane), central (tendency toward the cell center), and punctate/radial (clustering patterns). In the historical toolkit evaluation, rule-based thresholds mapped high peripheral and low central scores to cell-edge/membrane localization, low peripheral and high central scores to nuclear localization, and negative peripheral with non-significant central scores to cytoplasmic patterns [4, 6], projecting onto each dataset’s evaluated label set (whereas radial/punctate clustering corresponds to polarized patterns outside the retained three- and four-class ontologies). Their GitHub repository is provided if readers need more information: https://github.com/salzman-lab/SPRAWL.
- **locFISH** [26]. FISH-quant provides the original MATLAB code. The scores are for our benchmark adapter. Its provenance and equivalence to the MATLAB implementation remain unverified.

## C Hyper-parameters for Training GPSNet

We provide the detailed hyper-parameters used for training GPSNet in Table 7.

**Table 7:** Hyperparameters for GPSNet across datasets.

| **Dataset**<br>**Config** | **NIH/3T3** | **U-2 OS** | **Lung** |
|---|---|---|---|
| encoder depth | 6 |  |  |
| decoder depth | 6 |  |  |
| attention heads | 12 |  |  |
| hidden dim | 768 |  |  |
| mlp ratio | 4 |  |  |
| model size | 134.64M | 129.13M | 130.40M |
| optimizer | AdamW |  |  |
| learning rate | 1e-4 | 1e-5 | 1e-4 |
| weight decay | 0.01 | 0.03 | 0.03 |
| optimizer momentum | (0.9, 0.9) |  |  |
| effective batch size | 4 | 4 | 32 |
| learning rate schedule | linear warmup then constant |  |  |
| warmup steps | 33 | 1,000 | 5,000 |
| epochs | 10 | 5 | 5 |
| precision | bfloat16 |  |  |
| max grad norm | 1.0 |  |  |

## D Training and Comparator Selection

On Lung, Set Transformer uses a learning rate of 10^−5^ and recomputes batches with nonfinite gradients in FP32 before updating the weights. On NIH/3T3, PTv3 uses a voxel size of 0.1.

PointFISH encodes each gene’s 2D RNA cloud using supervised training without gene embeddings, compartment outlines, or simulation pretraining. For NIH/3T3, Set Transformer compares learning rates 10^−5^, 3×10^−5^, and 10^−4^. On U-2 OS it uses 10^−4^. For U-2 OS and Lung, PTv3 compares voxel sizes 0.01, 0.1, and 3.0 in standardized coordinates. PointFISH compares 10^−5^, 10^−4^, and 10^−3^, selecting 10^−4^ on each dataset. We select among candidate settings by mean validation BCE across three seeds, and fit class thresholds per seed by validation F1. GPSNet uses fixed settings. The abundance control uses 100/30/10 epochs on NIH/3T3/U-2 OS/Lung.

Set Transformer follows the SDPA mask convention in which True permits attention. PTv3 uses FP32 evaluation, deterministic serialization, and unique voxel indices, then maps features back to each RNA. The logs retain checkpoints, predictions, thresholds, and selection histories.

For the matched human study, all three neural baselines run on both datasets with FOV 0 excluded throughout selection. Epoch budgets are 10/5 for NIH/3T3/U-2 OS. The same candidate grids select learning rate 3 × 10^−5^ for Set Transformer, voxel size 0.1 for PTv3, and learning rate 10^−4^ for PointFISH on both datasets. The 137 and 214 eligible human pairs are identical across all methods, and no human label is used for model selection or threshold fitting.

## E Attention Semantics

The following pseudocode specifies the current forward semantics. It abstracts residual normalization and feed-forward operations inside each block; the repository implementation defines those operations. Absent-gene rows are excluded from loss and metrics. Neighborhood construction excludes self edges except where the preprocessing convention requires fallback handling; the full-attention control permits all valid keys, including self.

~~~
# RNA coordinates xy, gene IDs g, valid-RNA mask valid
h = coordinate_mlp(xy) + gene_embedding(g)
present = genes_present(g, valid)
neighbors = precomputed_knn(xy, valid, K=256)
for block in encoder:
  h = block(h, neighbors, valid)
q = learned_gene_queries
for block in decoder:
  q = block.self_attention(q, key_mask=present)
  # Allow query j to read only valid RNAs with g == j.
  q = block.cross_attention(q, h, gene_ids=g,
               valid=valid)
  q = block.feed_forward(q)
logits = classifier(q)
loss = binary_cross_entropy(logits[present],
              targets[present])
~~~

## F Query and Attention Diagnostics

All three seeds were analyzed, with 8/12/12 cells and 16/24/24 cell–gene pairs per seed for NIH/3T3, U-2 OS, and Lung. Examples were selected before inspecting predictions. Final-layer cross-attention weights were averaged across heads; perturbations swap RNA identities at the top 20% of positions while preserving counts, coordinates, neighborhoods, and target presence. Targets remain fixed across perturbations. Intervals use 2,000 matched seed/cell bootstrap replicates within the observed FOVs. Gene specificity is imposed by the decoder mask. Query-update similarities use partial rank correlations with training label profiles, controlling for abundance and detection prevalence. The correlations are descriptive because gene pairs are dependent.

### G Software and Numerical Regression

The experiments use PyTorch 2.10.0+cu128, and the sparse and grouped kernels use Triton 3.6.0. BF16 autocast uses FP32 parameters and loss, with TF32 and activation checkpointing where supported.

All four timing runs use the same checkpoint. Forward medians use 10 warmups and 30 repetitions. Training medians use three warmups and 10 repetitions of forward, BCE, backward, and AdamW. Memory refers to peak allocated GPU memory in decimal GB. The decoder retains the full vocabulary even though the cell contains 1,764 genes.

Across nine checkpoints, the largest absolute macro-F1 differences with sparse encoding and frozen thresholds are 0.0207, 0.0245, and 0.0017 pp in dataset order. Grouped-decoder checks use one seed-42 checkpoint per dataset and the complete test sets (20,926, 7,444, and 1,478,613 pairs). On NIH/3T3, macro-F1 moves from 72.4437% to 72.4537%. U-2 OS and Lung keep SDPA under automatic dispatch, with identical predictions. Fourteen tests cover outputs, gradients, precisions, padding, absent genes, and checkpoint compatibility.

At representative test-cell sizes, automatic grouping reduces NIH/3T3 forward time from 77.12 to 52.49 ms (15,460 RNAs); U-2 OS (9,306 RNAs) and Lung (279 RNAs, including batch 16) retain SDPA. The dispatch threshold uses timing rather than labels. No universal latency or memory advantage is claimed.

## References

[1] Žiga Avsec, Natasha Latysheva, Jun Cheng, Guido Novati, Kyle R Taylor, Tom Ward, Clare Bycroft, Lauren Nicolaisen, Eirini Arvaniti, Joshua Pan, et al. 2026. Advancing regulatory variant effect prediction with AlphaGenome. Nature 649 (2026), 1206–1218. doi:10.1038/s41586-025-10014-0

[2] Iz Beltagy, Matthew E Peters, and Arman Cohan. 2020. Longformer: The Long-Document Transformer. arXiv:2004.05150 doi:10.48550/arXiv.2004.05150

[3] Katherine Benjamin, Aneesha Bhandari, Jessica D Kepple, Rui Qi, Zhouchun Shang, Yanan Xing, Yanru An, Nannan Zhang, Yong Hou, Tanya L Crockford, et al. 2024. Multiscale topology classifies cells in subcellular spatial transcriptomics. Nature 630, 8018 (2024), 943–949. doi:10.1038/s41586-024-07563-1

[4] Rob Bierman, Jui M Dave, Daniel M Greif, and Julia Salzman. 2024. Statistical analysis supports pervasive RNA subcellular localization and alternative 3’UTR regulation. eLife 12 (2024), e87517. doi:10.7554/eLife.87517

[5] Bruker Spatial Biology. 2024. CosMx SMI 960-plex RNA FFPE NSCLC Dataset. https://brukerspatialbiology.com/products/cosmx-spatial-molecular-imager/ffpe-dataset/nsclc-ffpe-dataset/

[6] Adina R Buxbaum, Gal Haimovich, and Robert H Singer. 2015. In the right place at the right time: visualizing and understanding mRNA localization. Nature Reviews Molecular Cell Biology 16, 2 (2015), 95–109. doi:10.1038/nrm3918

[7] Nicolas Carion, Francisco Massa, Gabriel Synnaeve, Nicolas Usunier, Alexander Kirillov, and Sergey Zagoruyko. 2020. End-to-End Object Detection with Transformers. In Proceedings of the European Conference on Computer Vision (ECCV). Springer, 213–229.

[8] Lucia Cassella and Anne Ephrussi. 2022. Subcellular spatial transcriptomics identifies three mechanistically different classes of localizing RNAs. Nature Communications 13, 1 (2022), 6195. doi:10.1038/s41467-022-34004-2

[9] Kok Hao Chen, Alistair N Boettiger, Jeffrey R Moffitt, Siyuan Wang, and Xiaowei Zhuang. 2015. Spatially resolved, highly multiplexed RNA profiling in single cells. Science 348, 6233 (2015), aaa6090. doi:10.1126/science.aaa6090

[10] Bowen Cheng, Ishan Misra, Alexander G Schwing, Alexander Kirillov, and Rohit Girdhar. 2022. Masked-attention Mask Transformer for Universal Image Segmentation. In Proceedings of the IEEE/CVF Conference on Computer Vision and Pattern Recognition (CVPR). IEEE, 1280–1289.

[11] David H Douglas and Thomas K Peucker. 1973. Algorithms for the reduction of the number of points required to represent a digitized line or its caricature. Cartographica: The International Journal for Geographic Information and Geovisualization 10, 2 (1973), 112–122.

[12] Chee-Huat Linus Eng, Michael Lawson, Qian Zhu, Ruben Dries, Noushin Koulena, Yodai Takei, Jina Yun, Christopher Cronin, Christoph Karp, Guo-Cheng Yuan, and Long Cai. 2019. Transcriptome-scale super-resolved imaging in tissues by RNA seqFISH+. Nature 568, 7751 (2019), 235–239. doi:10.1038/s41586-019-1049-y

[13] Shanshan He, Ruchir Bhatt, Carl Brown, Emily A Brown, Derek L Buhr, Kan Chantranuvatana, Patrick Danaher, Dwayne Dunaway, Ryan G Garrison, Gary Geiss, et al. 2022. High-plex imaging of RNA and proteins at subcellular resolution in fixed tissue by spatial molecular imaging. Nature Biotechnology 40, 12 (2022), 1794–1806. doi:10.1038/s41587-022-01483-z

[14] Dan Hendrycks and Kevin Gimpel. 2016. Gaussian Error Linear Units (GELUs). arXiv:1606.08415 doi:10.48550/arXiv.1606.08415

[15] Arthur Imbert, Florian Mueller, and Thomas Walter. 2023. PointFISH: Learning Point Cloud Representations for RNA Localization Patterns. arXiv:2302.10923 doi:10.48550/arXiv.2302.10923

[16] John Jumper, Richard Evans, Alexander Pritzel, Tim Green, Michael Figurnov, Olaf Ronneberger, Kathryn Tunyasuvunakool, Russ Bates, Augustin Žídek, Anna Potapenko, et al. 2021. Highly accurate protein structure prediction with AlphaFold. Nature 596, 7873 (2021), 583–589. doi:10.1038/s41586-021-03819-2

[17] Jeanne Bentley Lawrence and Robert H Singer. 1986. Intracellular localization of messenger RNAs for cytoskeletal proteins. Cell 45, 3 (1986), 407–415.

[18] Juho Lee, Yoonho Lee, Jungtaek Kim, Adam Kosiorek, Seungjin Choi, and Yee Whye Teh. 2019. Set Transformer: A Framework for Attention-based Permutation-Invariant Neural Networks. In Proceedings of the 36th International Conference on Machine Learning (ICML) (Proceedings of Machine Learning Research, Vol. 97). PMLR, 3744–3753.

[19] Hiren Madhu, João Felipe Rocha, Tinglin Huang, Siddharth Viswanath, Smita Krishnaswamy, and Rex Ying. 2026. HEIST: A Graph Foundation Model for Spatial Transcriptomics and Proteomics Data. In International Conference on Learning Representations (ICLR).

[20] Clarence K Mah, Noorsher Ahmed, Nicole A Lopez, Dylan C Lam, Avery Pong, Alexander Monell, Colin Kern, Yuanyuan Han, Gino Prasad, Anthony J Cesnik, et al. 2024. Bento: a toolkit for subcellular analysis of spatial transcriptomics data. Genome Biology 25, 1 (2024), 82. doi:10.1186/s13059-024-03217-7

[21] Kelsey C Martin and Anne Ephrussi. 2009. mRNA localization: gene expression in the spatial dimension. Cell 136, 4 (2009), 719–730. doi:10.1016/j.cell.2009.01.044

[22] Lambda Moses and Lior Pachter. 2022. Museum of spatial transcriptomics. Nature Methods 19, 5 (2022), 534–546. doi:10.1038/s41592-022-01409-2

[23] NanoString Technologies. 2024. CosMx Spatial Molecular Imager. https://nanostring.com/products/cosmx-spatial-molecular-imager/ Accessed: May 13, 2024.

[24] Shreya Rajachandran, Qianlan Xu, Qiqi Cao, Xin Zhang, Fei Chen, Sarah M Mangiameli, and Haiqi Chen. 2025. Subcellular level spatial transcriptomics with PHOTON. Nature Communications 16, 1 (2025), 4457. doi:10.1038/s41467-025-59801-3

[25] Lindsay Romo, Emily S Mohn, and Neil Aronin. 2018. A fresh look at Huntingtin mRNA processing in Huntington’s disease. Journal of Huntington’s Disease 7, 2 (2018), 101–108. doi:10.3233/JHD-180292

[26] Aubin Samacoits, Racha Chouaib, Adham Safieddine, Abdel-Meneem Traboulsi, Wei Ouyang, Christophe Zimmer, Marion Peter, Edouard Bertrand, Thomas Walter, and Florian Mueller. 2018. A computational framework to study sub-cellular RNA localization. Nature Communications 9, 1 (2018), 4576. doi:10.1038/s41467-018-06868-w

[27] J Matthew Taliaferro, Eric T Wang, and Christopher B Burge. 2014. Genomic analysis of RNA localization. RNA Biology 11, 8 (2014), 1040–1050.

[28] Luyi Tian, Fei Chen, and Evan Z Macosko. 2023. The expanding vistas of spatial transcriptomics. Nature Biotechnology 41, 6 (2023), 773–782. doi:10.1038/s41587-022-01448-2

[29] Jade Xiaoqing Wang and Xiang Zhou. 2025. ELLA: modeling subcellular spatial variation of gene expression within cells in high-resolution spatial transcriptomics. Nature Communications 16, 1 (2025), 9920. doi:10.1038/s41467-025-64867-0

[30] Cameron G Williams, Hyun Jae Lee, Takahiro Asatsuma, Roser Vento-Tormo, and Ashraful Haque. 2022. An introduction to spatial transcriptomics for biomedical research. Genome Medicine 14, 1 (2022), 68. doi:10.1186/s13073-022-01075-1

[31] Xiaoyang Wu, Li Jiang, Peng-Shuai Wang, Zhijian Liu, Xihui Liu, Yu Qiao, Wanli Ouyang, Tong He, and Hengshuang Zhao. 2024. Point Transformer V3: Simpler, Faster, Stronger. In Proceedings of the IEEE/CVF Conference on Computer Vision and Pattern Recognition (CVPR). IEEE, 4840–4851.

[32] Guanao Yan, Shuo Harper Hua, and Jingyi Jessica Li. 2025. Categorization of 34 computational methods to detect spatially variable genes from spatially resolved transcriptomics data. Nature Communications 16, 1 (2025), 1141. doi:10.1038/s41467-025-56080-w

[33] Fan Yang, Wenchuan Wang, Fang Wang, Yuan Fang, Duyu Tang, Junzhou Huang, Hui Lu, and Jianhua Yao. 2022. scBERT as a large-scale pretrained deep language model for cell type annotation of single-cell RNA-seq data. Nature Machine Intelligence 4, 10 (2022), 852–866. doi:10.1038/s42256-022-00534-z

[34] Biao Zhang and Rico Sennrich. 2019. Root Mean Square Layer Normalization. In Advances in Neural Information Processing Systems (NeurIPS), Vol. 32. Curran Associates, Inc., 12360–12371.

